# Insights into TRIM24 regulation during hepatic fibrosis

**DOI:** 10.64898/2026.12.23.776362

**Authors:** Rebecca Youssef, Philippe Gervois, Marie-Benedicte Romond

**Affiliations:** Univ. Lille, CHU Lille, Laboratoire de Virologie – ULR 3610, F-59000 Lille, France

**Keywords:** TRIM24, HNF4α, hepatocyte, liver, TGFβ

## Abstract

Contribution of Tripartite motif-containing 24 (TRIM24) during fibrosis remains largely unknown. Herein, Trim24 and hepatocyte identity-associated markers were quantified in liver samples from two murine models and a human cohort. Changes in the markers expression were also analyzed in precision-cut liver slices (PCLS), murine Hepa1-6 cells and human immortalized hepatocytes (IHH). TRIM24 protein abundance was reduced in liver samples from diseased mice and human. However, the vehicle alone significantly reduced TRIM24 protein without inducing fibrosis. Moreover, changes in TRIM24 mRNA abundance contrasted with the protein ones. Still, PCLS showed consistent parallelism in variations of RNA and protein levels in a profibrogenic context. In hepatocytes-like cells, the profibrogenic TGFβ-1 induced in the sole murine line Trim24 RNA down expression without affecting the protein level. In IHH cells, silencing or transfection of TRIM24 did not affect HNF4α-P1 and P2 expression. In contrast, co-transfection with HNF4a-P1 and HNF4a-P2 induced a partial down expression of TRIM24 transcript in a profibrogenic context. Altogether, the TRIM24 protein reduction in the liver was not restricted to fibrosis and indicated a cell involvement extending beyond just hepatocytes. A possible regulation through HNF4α-P1 and to a lesser extent HNF4α-P2 in profibrogenic context needs further investigation.

## Introduction

Chronic liver diseases, including alcohol-associated liver disease (ALD) (Åberg et al. 2024) and metabolic dysfunction-associated steatotic liver disease (MASLD) (Tilg et al. 2026), are major causes of liver-related morbidity and mortality worldwide (Devarbhavi et al. 2023). Despite their distinct etiologies, these diseases share common pathological features, including persistent hepatocellular injury, inflammation and progressive fibrosis (Gallage et al. 2026). Injured hepatocytes initiate inflammatory responses involving the activation of resident and recruited immune cells and the release of pro-inflammatory mediators, such as tumors necrosis factor-α (TNF-α), interleukin-1β (IL-1β) and C-C motif chemokine ligand 2 (CCL2) (Brempelis and Crispe 2016). Sustained injury and inflammatory signaling promote the activation of hepatic stellate cells (HSCs) into extracellular matrix-producing myofibroblasts, notably through transforming growth factor-β (TGF-β) signaling, leading to progressive tissue remodeling and fibrosis (Koyama and Brenner 2017). Beyond these structural alterations, chronic liver disease is increasingly recognized as a disorder of hepatocyte identity, in which disruption of the transcriptional programs governing hepatocyte differentiation contributes to progressive hepatic dysfunction (Berasain et al. 2023).

Hepatocyte identity is established and maintained by an interconnected network of liver-enriched transcription factors, including hepatocyte nuclear factor 4α (HNF4α), CCAAT/enhancer-binding protein α (CEBPA) and ONECUT1 (Dubois-Chevalier et al. 2023). Among these, HNF4α is a central regulator of hepatocyte differentiation and function, controlling the expression of genes involved in lipid and glucose metabolism, detoxification and protein synthesis (Kotulkar et al. 2023). Impairment of HNF4α expression and activity has been associated with hepatocyte dedifferentiation and loss of liver function during chronic liver disease. Importantly, restoration of HNF4α expression in an experimental model of advanced cirrhosis re-established hepatocyte-specific transcriptional programs and improved liver function, demonstrating the functional relevance of transcriptional dysregulation in chronic hepatic failure (Nishikawa and Osaki 2015; Gunewardena et al. 2022). These observations highlight the importance of identifying the regulatory mechanisms that preserve hepatocyte identity during liver injury.

The *HNF4α* gene is transcribed from two alternative promotors, P1 and P2, generating distinct classes of HNF4α isoforms that differ in their N-terminal domains and transcriptional regulatory properties (Lambert et al. 2020; Radi et al. 2023). Whereas both promoters are active during liver development, P1-derived isoforms predominate in the adult liver (Briançon et al. 2004). Unlike P2-derived isoforms, P1-HNF4α isoforms contains the N-terminal activation function-1 (AF-1) domain, which contributes to their transcriptional activity (Babeu 2014). Recent evidence indicates that P1- and P2-derived HNF4α isoforms regulate distinct hepatic transcriptional and metabolic programs, suggesting that their relative expression may influence hepatocyte phenotype and function (Deans et al. 2023). However, the mechanisms governing their differential regulation during liver injury and fibrosis remain incompletely understood.

In addition to transcription factors, chromatin-associated co-regulators contribute to the regulation of tissue-specific gene expression. Tripartite motif-containing 24 (TRIM24), also known as transcription intermediary factor 1α (TIF1α), is a transcriptional co-regulator that recognizes specific histone modification patterns through its tandem plant homeodomain (PHD) and bromodomain, thereby linking chromatin organization to transcriptional regulation (Tsai et al. 2010; Herquel et al. 2011). In the liver, genetic inactivation of *Trim24* in mice leads to spontaneous hepatic steatosis, hepatocellular injury, inflammation and fibrosis, ultimately progressing to hepatocellular carcinoma (Jiang et al. 2015). These findings establish TRIM24 as an important regulator of hepatic homeostasis. Nevertheless, whether TRIM24 expression is altered during chronic liver injury of different etiologies and whether such alterations contribute to the disruption of HNF4α isoform expression and hepatocyte identity-associated transcriptional programs remain largely unexplored.

Among the signaling pathways activated during liver injury, TGF-β is a central mediator of fibrogenesis but can also influence hepatocyte differentiation (Argemi et al. 2019). In particular, TGF-β-induced expression of the transcriptional repressor SNAIL has been linked to the repression of HNF4α expression in hepatocytes (Cicchini et al. 2006). This suggests that profibrotic signaling may contribute to the loss of hepatocyte identity independently of its established effects on extracellular matrix deposition. Whether TRIM24 and other hepatocyte identity-associated transcriptional regulators are differentially affected by profibrotic and inflammatory stimuli remains unclear. Precision-cut liver slices (PCLS) provide a complementary *ex vivo* model for investigating these processes within a preserved multicellular tissue architecture. Notably, mouse PCLS undergo culture-associated injury followed by spontaneous induction of fibrogenic markers, including *Acta2, Col1a1* and *Col5a2,* after five days of culture (Dewyse et al. 2022), providing a relevant experimental context in which to investigate the relationship between fibrogenic responses and hepatocyte transcriptional alterations.

In this study, we investigated TRIM24 expression during liver injury and fibrosis. Using complementary *in vivo*, *ex vivo* and *in vitro* experimental models, together with human liver samples, we examined whether alterations in TRIM24 expression and HNF4α isoform regulation represent common features of liver fibrosis across distinct etiologies. We further investigated the effects of profibrotic and inflammatory stimuli on hepatocyte identity-associated transcriptional regulators and assessed the contribution of TRIM24 to the maintenance of these transcriptional programs. Through this integrated approach, we aimed to elucidate the position of TRIM24 in the transcriptional alterations associated with hepatocyte identity loss during liver fibrosis.

## MATERIALS AND METHODS

Details regarding reagents and tools used in this study can be found in *Supplementary Table 1*.

### Precision-cut liver slices (PCLS)

Eight-week-old wild-type female C5BL/6J mice were purchased from Charles River and allowed a minimum one-week acclimation period before experiments. Female mice, chosen because they express higher levels of *Trim24*, were housed in standard cages under controlled temperature (22-24°C) with a 12-hour light-dark cycle, in accordance with institutional guidelines. Mice were sacrificed by cervical dislocation, and their livers were collected into Hanks’ Balanced Salt Solution (HBSS, Gibco) at 4°C. The liver lobes were fixed into a tissue platen using cyanoacrylate glue, and cut using a vibratome tissue slicer (Campden Instruments) with the following settings: frequency: 80 Hz; thickness: 200µM, speed: 0.33 mm/s and temperature: 4°C. The collected slices were transferred onto a 30 mm Millicell cell culture insert (Millipore) in a 35 mm culture plate containing glucose-free Dulbecco’s Modified Eagle Medium (DMEM; Sigma-Aldrich) supplemented with 10% fetal calf serum (FBS; Dutscher), 25 mM glucose (Sigma-Aldrich), 10 mM HEPES (Gibco), 1% GlutaMAX (Gibco), 4 mM sodium bicarbonate (Gibco) and 100 U/mL penicillin-streptomycin (Gibco). Slices were cultured in a humidified incubator without CO2 at 36°C and media was renewed after three days. Slices were collected on the day of preparation (D0) or after 5 days of culture (D5) and frozen at -20°C until being further processed for protein or RNA extraction.

### Cell culture and treatment

Hepatocyte cell lines used in this study include murine Hepa1-6 (ATCC) and human IHH → HepG2 cells (Schippers et al. 1997). Hepa1-6 cells were grown in DMEM (Gibco) supplemented with 10% fetal bovine serum (FBS; Dutscher). IHH cells were cultured in William’s medium (Gibco) supplemented with 10% FBS and 2mM L-glutamin (Gibco), 50nM of dexamethanose (sigma) and 20 mU/ml of bovin insulin (Sigma). All cells were cultured in media containing 100 U/mL penicillin-streptomycin (Gibco) at 37°C in a humidified environment with 5% CO2. Cell-lines were routinely monitored for mycoplasma contamination. Treatments consisted in exposing cells for 24 hours to 0.1-10 ng/ml TGFβ (R&D Sstems), 1-50 ng/ml IL-1β (Biolegend) or 1-50ng/ml TNFα (R&D Systems).

### RNA extraction and Real-time PCR analysis of gene expression

Total RNA as extracted from cells using the Nucleospin RNA kit (Macherey-Nagel) according to the manufacturer’s protocol. RNA concentration was measured using Nanodrop ND-100 (Ozyme). Reverse transcription was performed using the High-Capacity cDNA reverse transcription kit (Applied Biosystems) and 1µg of total RNA. Quantitative PCR was performed on an QuantStudio 3 (Applied Biosystems) using Takyon Low ROX SYBR 2X MasterMix blue dTTP (Eurogentec) or (ThermoFisher). All primers were designed to hybridize to different zones, generated single amplicons as checked by melting curve dissociation and allowed for >90% PCR efficiency. The primer sequences are listed in the *supplementary Table 1.* Gene expression was normalized to housekeeping genes, *peptidylprolyl isomerase A (PPIA)* for IHH cells and *TATA-Box binding protein (Tbp)* for Hepa1-6 cells and mouse samples and changes in gene expression were calculated using the delta CT method.

### Protein extraction and protein quantification

Total protein extracts were obtained by lysing cells in high salt buffer. Samples were collected in PBS, centrifuged at 400g for 5 minutes at 4°C, and the collected pellet was resuspended in 50µl of high salt buffer (25mM Tris pH7.5, 500mM NaCl, 2mM EDTA, 0.5% NP-40). After 30 minutes of incubation, a 10 minutes sonication (30 seconds ON/30 seconds OFF) was performed, followed by a 10 minutes centrifugation at 16000g at 4°C, and the supernatent was saved. Protein quantification was carried out using PierceTM BCA Protein Assay Kit. 20µg of total proteins were separated by 10% SDS-PAGE and immunodetected using the primary antibodies listed in *Supplementary Table 1*. HRP-conjugated secondary antibodies from Sigma-Aldrich were used from detection. Thermo Fisher Scientific’s iBrightTM CL1500 Imaging System was used to capture the images.

### Samples used for qPCR and western blot analysis

#### Human samples

Frozen specimens were obtained from the TargetOH cohort (University Hospital, Lille 2026). The number of samples from group A (patients with acute alcoholic hepatitis) and group B1 (patients with alcoholic cirrhosis) were 5 per group for RNA quantification and for protein determination, respectively. Control samples (n=7 for RNA quantification, n=5 for protein determination) consisted in fragments of normal liver tissues obtained from patients who underwent liver resection for hepatic tumors (Bobowski-Gerard et al. 2022).

#### Mouse samples

with the aim of reducing and refining the use of animal models in preclinical research, RNA and protein analyses were performed using available samples from previously published mouse models of liver fibrosis induced by CCl_4_ injections or a CDAA diet (Bobowski-Gerard et al. 2022). Briefly, liver fibrosis was induced either by intraperitoneal injection of carbon tetrachloride (CCl4; Sigma-Aldrich) or vehicle (olive oil, sham group) three times per week for 8 weeks or by feeding ad libitum a choline-deficient, L-amino acid-defined diet supplemented with 35% sucrose, 21% fat, and 2% cholesterol (CDAA-HFSC). Control mice were fed a chow diet comprising 12% sucrose and 7% fat.

#### Western blot quantification

The intensity of Western blot bands was assessed using ImageJ software (NIH). Prior to densitometric analysis, all images were transformed to 32-bit grayscale. The resulting intensity profile was used to calculate the integrated density (area under the curve, or AUC) for each band. Protein expression levels were normalized to the corresponding HSP90, which served as the loading control, and quantified from the same membrane using the same analytical protocol. Normalized data were then utilized in all statistical analyses.

### siRNA-mediated gene silencing and TGF-β treatment

Cells were transfected with small interfering RNAs (siRNAs) using JetPRIME transfection reagent (Polyplus Transfection) according to the manufacturer’s instructions. siRNA targeting TRIM24 (siTRIM24) was used to silence endogenous TRIM24 expression, whereas a non-targeting control siRNA (siCtrl) was used as a negative control. siTRIM24 and siCtrl were used at the same final concentration in all experiments. Twenty-four hours after transfection, cells were treated with TGF-β for an additional 24 h. Cells transfected with siCtrl were subjected to the same TGF-β treatment conditions as siTRIM24-transfected cells. The sequences and/or specifications of the siRNAs used in this study are provided in *Supplementary Table 1*.

### Plasmid transfection and TGF-β treatment

Plasmid transfection was performed using JetPRIME transfection reagent (Polyplus Transfection) according to the manufacturer’s instructions. Cells were transfected with either pcDNA3-huHNF4α2 (HNF4α-P1) or pcDNA3-huHNF4α8 (HNF4α-P2), or pCMX-Flag-huTRIM24. HNF4α2 and HNF4α8 differ exclusively in their N-terminal regions, which distinguish the P1- and P2-derived isoforms, respectively. Empty expression vectors were used as controls.

For co-transfection experiments, the amount of pCMX-Flag-huTRIM24 plasmid was maintained at five-fold higher than that of the HNF4α-P1 or HNF4α-P2 expression plasmids. When TRIM24 was not co-expressed, the corresponding amount of empty plasmid was added to maintain an equivalent total amount of transfected DNA and to preserve the same plasmid ratio across experimental conditions. Twenty-four hours after transfection, cells were treated with TGF-β for an additional 24 h. The plasmids used in this study are listed in *Supplementary Table 1*.

### Statistical analysis

Mouse data were analyzed using one-way analysis of variance (ANOVA) and Tukey’s multiple-comparisons post hoc test to assess RNA expression differences among experimental groups. Differences in protein data from the same experimental model were evaluated using the Kruskal-Wallis test, followed by Dunn’s multiple-comparisons post hoc test, with P-values corrected using Benjamini-Hochberg (BH) process. In order to see the general distribution of samples based on their molecular expression profiles and the contribution of the examined factors, principal component analysis (PCA) was also carried out.

In precision-cut liver slice (PCLS) tests, RNA and protein expression levels were compared between freshly made slices on day 0 (D0) and equivalent slices after 5 days of culture (D5). Since D0 and D5 data were from matched samples, paired Student’s t-tests were used for comparisons. P-values were corrected for multiple testing using the BH method. PCA was also used to display the overall difference between D0 and D5 samples, as well as the contribution of the investigated molecular variables.

For Hepa1-6 cell experiments, RNA expression data were analyzed by three ways ANOVA with TGF-β1, IL-1 and LPS as variables. Linear regression was used to estimate the effect of TGFβ1 dosing onto *Tgfβ*1 and 2. Effect of 1ng TGFβ/ml onto Trim24 and HNF4α proteins were compared using paired t test. PCA was used to clustering data according to the TGFb1 dosing. Effect of TRIM24 silencing on RNAs data was analyzed using ANCOVA with silencing as qualitative variable.

RNA expression data from human samples were analyzed using the Kruskal-Wallis test followed by Dunn’s multiple-comparisons post hoc test with Benjamini-Hochberg correction for multiple testing. For IHH cell experiments, transcripts values from TRIM24 silencing experiments were analyzed using ANCOVA. Protein amounts prior and following TGF-β1 were compared using Tukey’s multiple-comparisons post hoc test. Overexpression experiments were analyzed at both the RNA and protein levels using two-way ANOVA, with transfection condition and TGF-β treatment as experimental factors, including their interaction. Tukey’s multiple-comparisons post hoc test was subsequently performed for pairwise comparisons between experimental conditions.

Where applicable, significant pairwise comparisons are indicated by brackets in the corresponding figures. Statistical significance was defined as P < 0.05. Statistical analyses and graphical representations were performed using R software.

## RESULTS

### TRIM24 protein was reduced in liver samples with fibrosis or following olive oil injection

To characterize transcriptional changes associated with liver fibrosis, we first assessed hepatic expression of a few genes including *Hnf4α* and *Trim24* using samples from two mouse models of chronic liver injury induced either by carbon tetrachloride (CCl_4_), or by a choline-deficient, amino acid-defined (CDAA) diet. The respective control groups were either olive oil (sham group) or chow-diet (control).

Except for *Dio 1* (*supplementary Fig. 1*), induction of fibrosis was associated with changes in expression of the selected genes (Figure 1). However, only a few genes responded similarly following either induction. Actually, expression of *Tgf-β2* and *Myc* was significantly increased in the fibrotic groups compared with control and sham mice, whereas *Cux2* and *Ugt2b1* were significantly downregulated relative to both control and sham mice. *Cux2* was already downregulated in sham group as compared to controls (Figure 1 – A).

**Figure 1:**
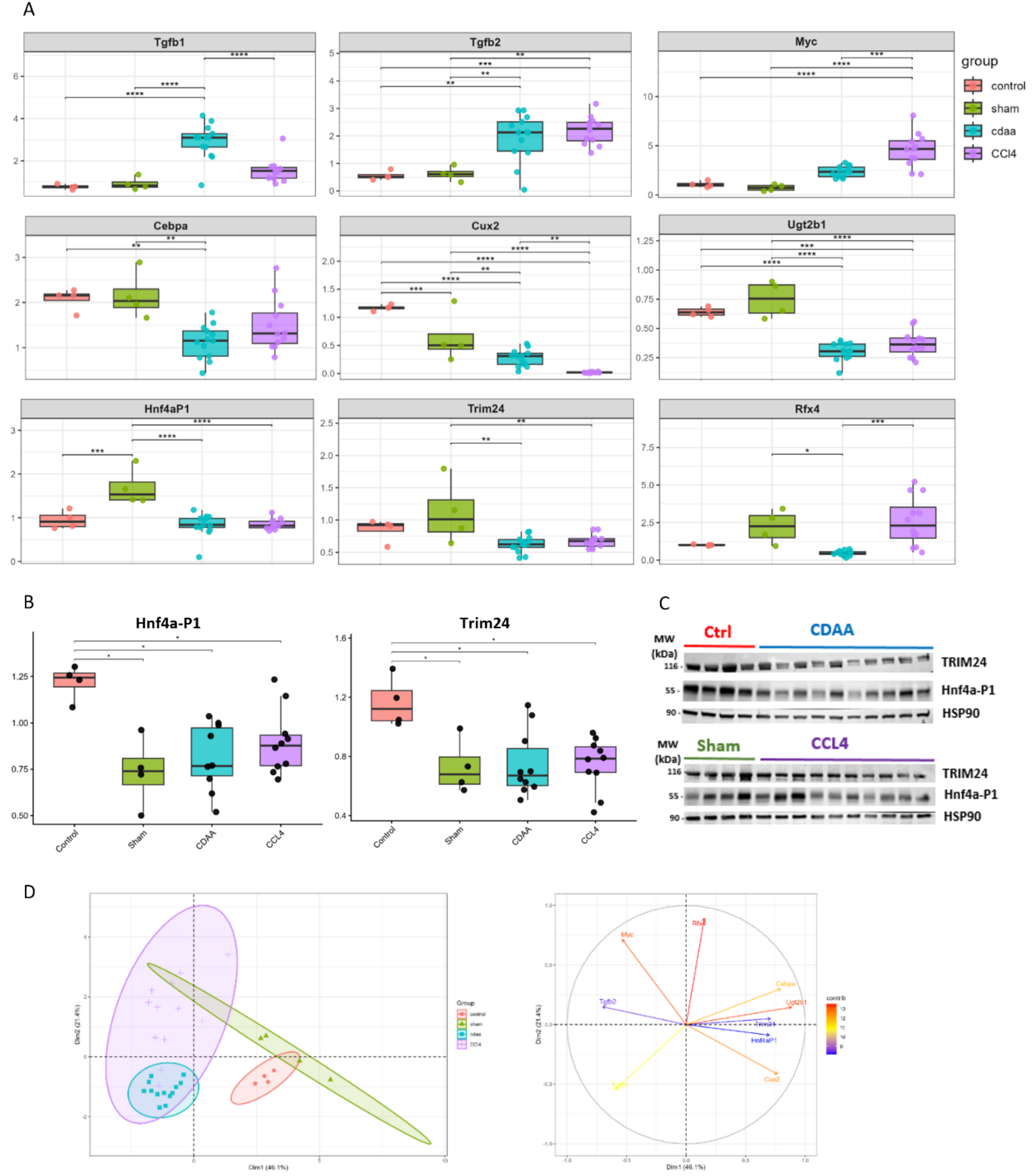
Changes in RNA (A) and protein (B, C) expression of selected genes in murine liver tissue following induction of fibrosis by diet or carbon tetrachloride (CCl4) administration. (A) Quantitative real-time PCR (qPCR) analysis of the indicated genes in liver samples from mice subjected to a control diet, sham treatment (olive oil injection), a choline-deficient amino acid-defined (CDAA) diet, or CCl4 administration. Statistical analysis was performed using one-way analysis of variance (ANOVA) followed by Turkey’s multiple-comparisons post hoc test. (B) Relative HNF4α-P1 and TRIM24 protein abundance in liver tissue from the same experimental groups. Statistical analysis was performed using the Kruskal-Wallis test followed by Dunn’s multiple-comparisons post hoc test with Benjamini-Hochberg correction for multiple testing. (C) Western blots showing HNF4α-P1 and TRIM24 protein abundance in liver tissue from the indicated experimental groups. HSP90 was used as a loading control. (D) Principal component analysis (PCA) of relative mRNA expression levels of Cebpa, Cux2, Hnf4α-P1, Myc, Rfx4, Tgfb1, Tgfb2, Trim24, and Ugt2b1. The score plot (left) shows the distribution of samles according the experimental group, with ellipses representing 95% confidence intervals. The variable factor map (right) shows the relationships between the investigated genes and the first two principal components. The percentage of variance explained by each principal component is indicated on the corresponding axis. Box plots show the median and interquartile range (IQR), with whiskers extending to the most extreme values within 1.5 x IQR. Significant pairwise comparisons are indicated by brackets: *p<0.005; **P<0.01; ***P<0.001; ****P<0.0001.

On other hand, *Cepba* and *Tgf-β1* expression responded only to the diet induction, with respectively down and upregulation in the CDAA group. These results indicate that, despite a common fibrotic phenotype, the transcriptional response can differ according to the fibrogenic stimulus.

The three last genes showed primarily a reduced expression in the CDAA group as compared to the sole sham group. Besides, olive oil itself induced a significant upregulation of *Hnf4α-P1* expression. To ascertain the involvement of the vehicle in *Hnf4α-P1* and *Trim24* changes, the protein content of the samples was determined. Contrary to the transcript responses, HNF4α-P1 as well as TRIM24 proteins were significantly decreased in sham samples compared with the control group. On one hand, discrepancy between transcript and protein levels likely reflected differences in their temporal dynamics and stability, with transcript levels revealing fast changes occurring during sample collection and processing, and protein abundance providing a more stable representation of the biological response (Figure 1 – B , C). On the other hand, the lower translated protein content following the sole vehicle administration questioned their association with fibrosis.

Moreover, principal component analysis (PCA) showed that the control group clustered separately from the two fibrotic groups contrasting with the overlapping of sham and CCl4 confidence ellipses (Figure 1 – D). The map exemplifying each gene contribution to the model emphasized the involvement of *Rfx4, Ugt2b, Myc, Cux2, Cepba* and *Tgf-β1* genes with several exhibiting no difference in their RNA expression between sham and CCL4 samples. Besides, the uncertainly of *Hnf4α-P1* and *Trim24* RNAs response to olive oil casted doubt on their representativity and demanded a more thorough exploration.

To clarify *Hnf4α-P1* and *Trim24* variation in their expression following liver injury, precision-cut liver slices (PCLS) collected from healthy mice where cultured for 5 days (D5) to favor the fibrogenic phenotype. PCLS exhibited a significant decrease in *Hnf4α-P1* and *Trim24* expression at both the mRNA and protein levels. Conversely, the expression of the profibrotic cytokines *Tgf-β1* and *Tgf-β2* was increased at D5, consistent with the acquisition of a fibrogenic phenotype during prolonged culture (Figure 2 - A, B). Principal component analysis (PCA) of the gene transcripts reflected the steady down and upregulation of the selected genes with a clustering according to the fibrogenic phenotype (Figure 2 - C). *Hnf4α* and *Trim24* were associated with the healthy profile, whereas *Tgf-β1* and *Tgf-β2* contributed to the fibrogenic phenotype.

**Figure 2:**
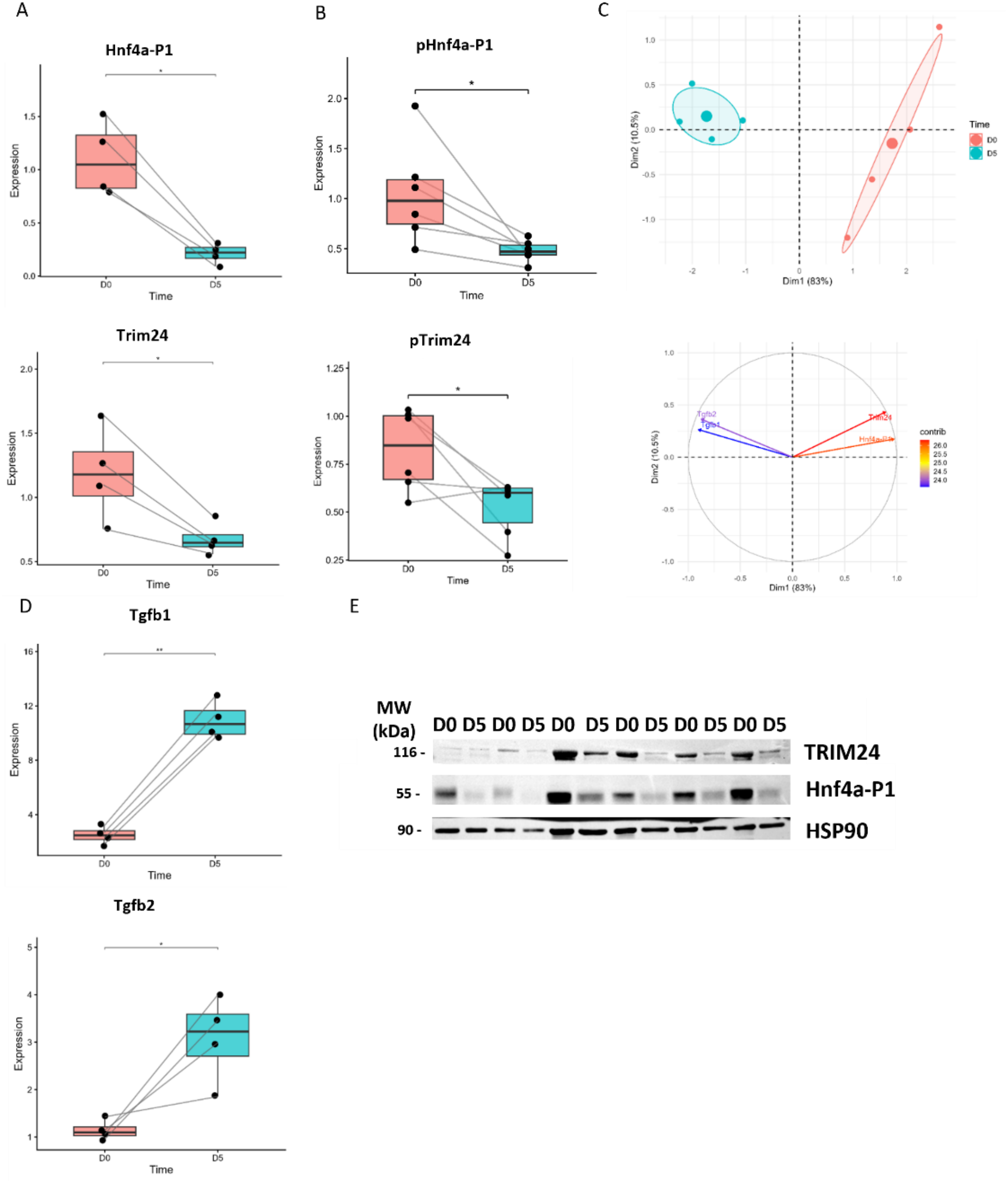
Changes in RNA and protein expression of selected genes during precision-cut liver slice (PCLS) culture. (A) Hnf4α-P1 mRNA expression and HNF4α-P1 protein abundance in precision-cut liver slices (PCLS) at day 0 (D0) and day 5 (D5) of culture. (B) Trim24 mRNA expression and TRIM24 protein abundance in PCLS at D0 and D5. (C) Principal component analysis (PCA) of relative mRNA expression levels of Hnf4α-P1, Trim24, Tgf-β1, and Tgf-β2. The score plot (top) shows the distribution of D0 and D5 samples. The variable factor map (bottom) shows the relationships between the investigated genes and the first two principal components. The percentage of variance explained by each principal component is indicated on the corresponding axis. (D) Tgf-β1 and Tgf-β2 mRNA expression in PCLS at D0 and D5. (E) Western blots showing TRIM24 and HNF4α-P1 protein abundance, with HSP90 used as a loading control, in matched PCLS samples collected at D0 and D5. Box plots show the median and interquartile range (IQR), with whiskers extending to the most extreme values within 1.5 x IQR. Connecting lines indicate matched samples at D0 and D5 Statistical analysis was performed using paired Student’s t-test with Benjamini-Hochberg correction for multiple testing. Significant pairwise comparisons are indicated by brackets: *P<0.05; **P<0.01.

### TGF-β1, the main factor influencing Trim24 RNA in Hepa1-6 cells, did not induce significant protein reduction

The specific response of a few genes to the sole diet induction interrogated the possible involvement of the bacterial translocation from the intestine, particularly Gram negative bacteria (Chen et al. 2017) as well as the resulting modulation of TGF-β signaling by TLR4-MyD88—NF-kB axis (Seki et al. 2007). Three factors, i.e. LPS, TGF-β1 and IL-1β, were thus tested in Hepa-6 cells for their influence on a panel of genes including *Trim24.* As expected, treatment with LPS, independently or in association with IL-1β, upregulated significantly Ccl2 expression, a well-established marker of LPS-induced cellular activation (Figure 3 - A). TGF-β1 and IL-1β also influenced significantly Ccl2 transcription, independently or in association. Downregulation of *Fxr* expression was shown only after treatment with TGF-β1 or IL-1β was observed. Downregulation of *Onecut1* transcription was observed only when Hepa1-6 cells were incubated with LPS or TGF-β1. Changes in *Trim24, Hnf4α-P1, Col1a1* were observed only after TGF-β treatment (Figure 3 - B). Down regulation of *Trim24, Hnf4α-P1* in Hepa1-6 cells evokes the changes observed during fibrogenic development in PCLS, that coincided with the upregulation of Tgf-β expression. Investigation of *Tgf-β1* and 2 expressions according to TGF-β1 stimulation showed a positive effect onto *Tgf-β1* but not *Tgf-β2* (linear regression, p=0.0846) in Hepa1-6 cells (Figure 3 - C). Besides, the lower dose for which the gene expressions clustered separately as 0.25ng TGF-β1/ml, indicating a dose-dependent response of the gene expression to the TGF-β1 factor (Figure 3 - D).

**Figure 3:**
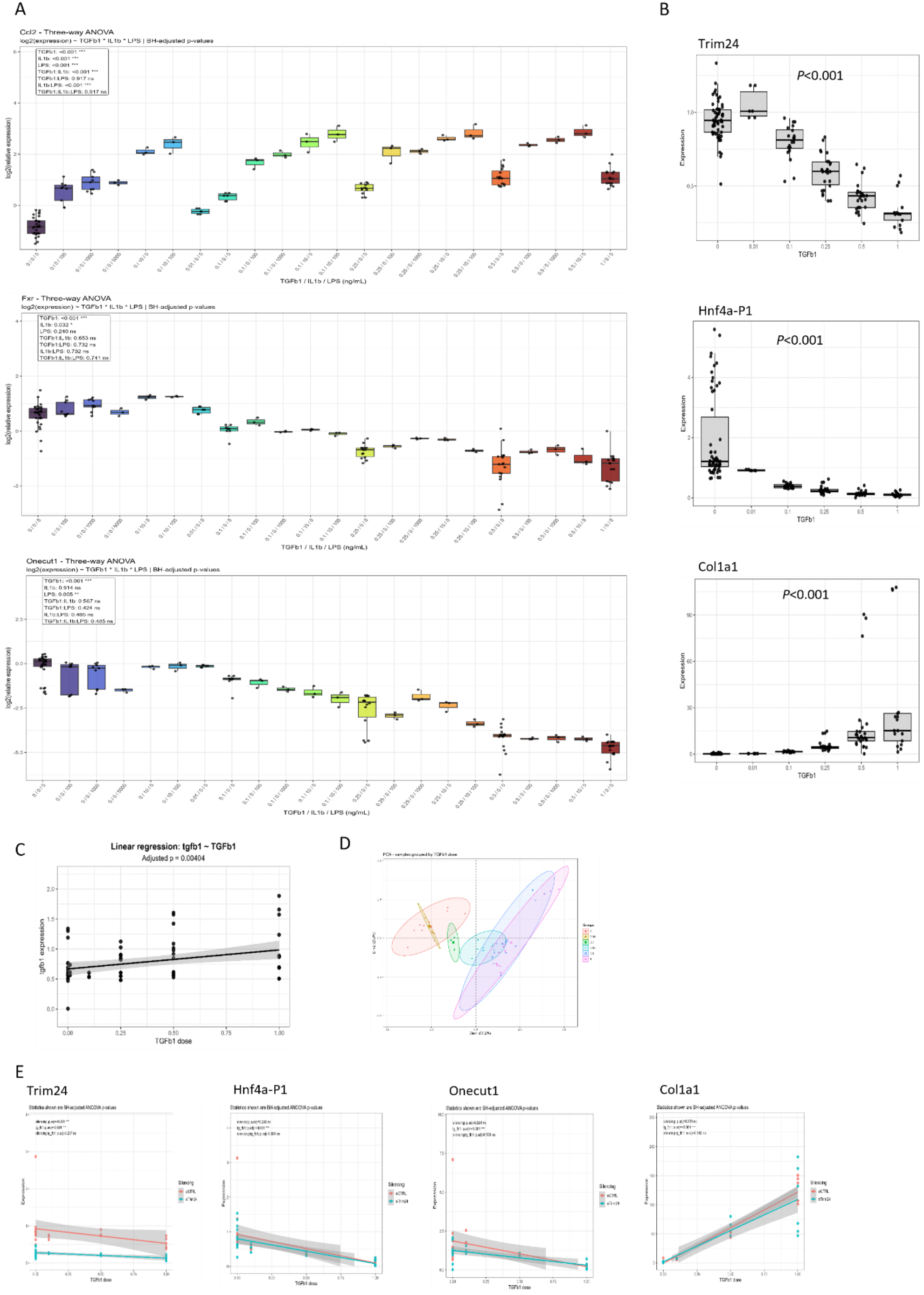
Effects of inflammatory and fibrogenic stimuli and TRIM24 silencing on gene expression in Hepa1-6 cells. (A-C) Relative mRNA expression of Ccl2, Fxr and Onecut1 in cells treated with the indicated concentrations and combinations of transforming growth factor β1 (TGF-β1), interleukin-1β (IL-1β) and lipopolysaccharide (LPS). Statistical analysis was performed on log_2_-transformed expression values using three-way ANOVA, with TGF-β1, IL-1β and LPS as experimental factors, including their interactions. (D-F) Relative mRNA expression of the indicated genes in cells exposed to increasing concentrations of TGF-β1 (0, 0.01, 0.1, 0.2, 0.5 and 1 ng/ml). (G) Linear regression analysis of Tgf-β1 expression as a function of TGF-β1 concentration. (H) Principal component analysis (PCA) of gene expression profiles according to TGF-β1 concentration. The score plot shows the distribution of samples according to TGF-β1 concentration. The percentage of variance explained by each principal component is indicated on the corresponding axis. (I-L) Relative mRNA expression of the indicated genes in cells transfected with control siRNA (siCtrl) or TRIM24-targeting siRNA (siTRIM24) and exposed to increasing concentrations of TGF-β1. Statistical analysis was performed using analysis of covariance (ANCOVA), with silencing as a categorical variable and TGF-β1 concentration as a continuous variable. Box plots show the median and interquartile range (IQR), with whiskers extending to the most extreme values within 1.5 x IQR. Solid lines represent fitted linear regression models, with shaded areas indicating 95% confidence intervals. Where indicated, P values were adjusted for multiple testing using Benjamini-Hochberg (BH) method. Ns, not significant; *P<0.05; **P<0.01; ***P<0.001.

To further explore the contribution of *Trim24* to the transcripts responses, Hepa1-6 cells were transfected with either TRIM24-specific siRNA (siTRIM24) or control siRNA (siCtrl), and gene expression was assessed in the presence and absence of TGF-β stimulation. *Trim24* expression was significantly reduced in siTRIM24-transfected cells (0.86 ± 0.5 vs 0.31 ± 0.2 relative expression, p=2.3 E-07), confirming the efficacy of the silencing approach (Figure 3E). However, TRIM24 depletion alone did not significantly alter expression of the other genes. When the factors mimicking the bacterial translocation were added to the medium, decreased *Trim24* transcripts after TGF-β1 addition was the sole change observed (p=1.21E-07). We then examined whether TGF-β still influenced the transcriptional response of the other genes in the context of TRIM24 silencing. TGF-β induced the same changes on the genes in siTRIM24 transfected cells as observed in native Hepa1-6 cells. But TGF-β1 effect was similar in siCtrl- as siTRIM24-transfected cells (Figure 3E).

At the protein level, under basal conditions, 1ng TGF-β1/ml did not significantly change the TRIM24 protein abundance (1.30 ± 1.1 vs 1.00 ± 0.7), whilst it induced a reduced HNF4α protein abundance (2.0 ± 0. Vs 1.1 ± 0.2, p=0.009016). TRIM24 protein abundance was lower in siTRIM24-transfected cells than in siCtrl-transfected cells. But the abundance is still in the range of values detected in native cells.

Together, these results show that TGF-β1 is a major factor modulating *Trim24* RNA but does not modulate its protein level even at 1ng/ml. The silencing of *Trim24* although significant did not abolish its protein forms. Besides, the silencing did not significantly alter the expression of the other investigated genes in Hepa1-6 cells.

### Human fibrotic samples exhibited altered TRIM24 expression at RNA and protein levels

To assess the relevance of the molecular changes identified in the experimental models of liver fibrosis, gene RNAs were quantified in samples obtained from patients undergoing surgery for tumor ablation (normal liver tissue used as control) or liver transplantation (cohort TargetOH) in a context of acute alcoholic hepatitis (group A) or alcoholic cirrhosis (group B1) at both the transcript and protein levels (Figure 4).

**Figure 4:**
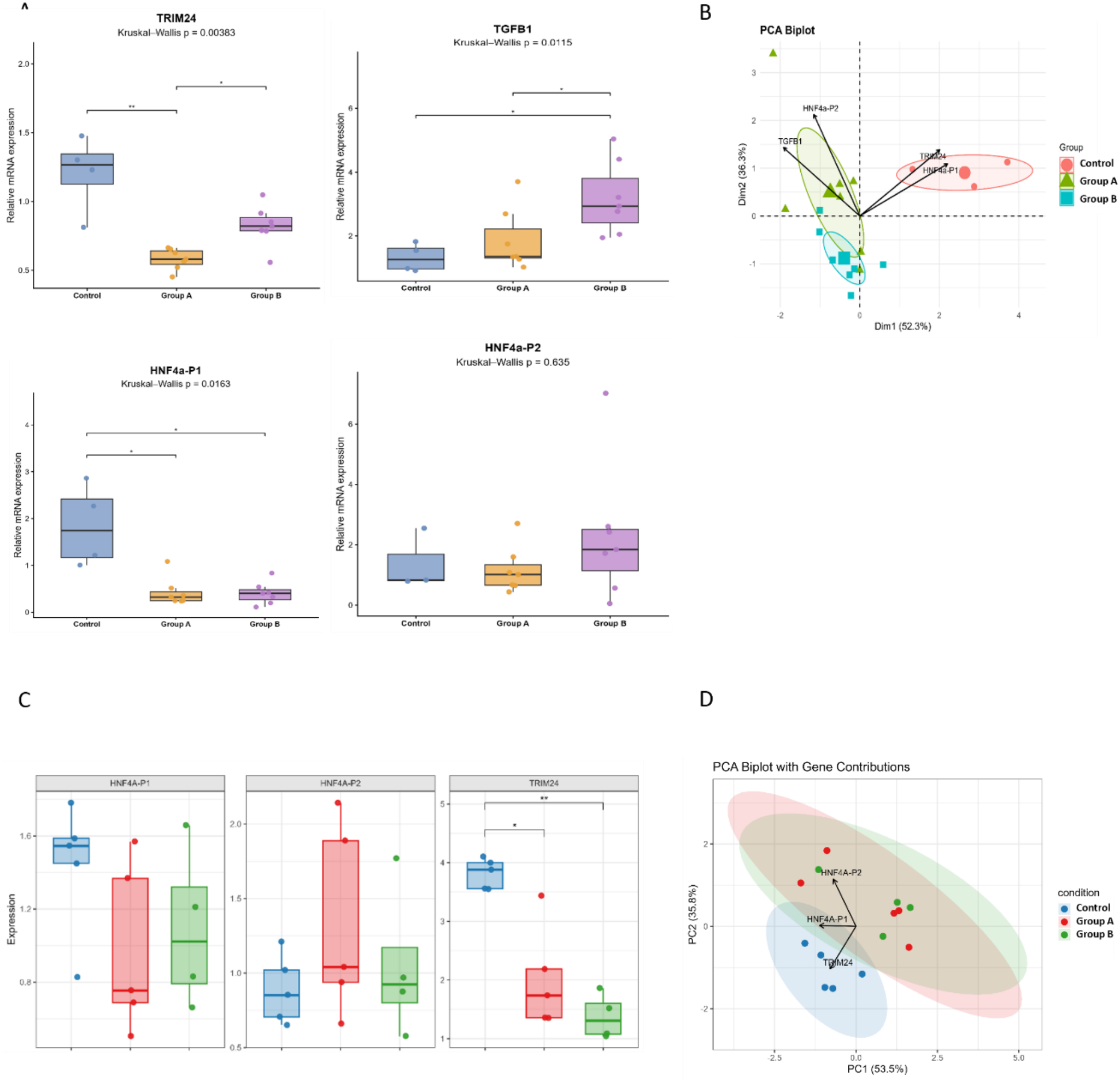
RNA and protein expression of selected genes in human liver samples. (A) Relative mRNA expression of TRIM24, TGF-β1, HNF4α-P1, and HNF4α-P2 in human liver samples divided into three groups Control, Group A, and Froup B. Statistical analysis was performed using the Kruskal-Wallis test followed by Dunn’s multiple-comparisons post hoc test with Benjamini-Hochberg correction for multiple testing. (B) Principal component analysis (PCA) of relative mRNA expression levels of TRIM24, TGF-β1, HNF4α-P1, and HNF4α-P2. The biplot shows shows the distribution of samples according to experimental group and the relationships between the investigated genes and the first two principal components. (C) Relative protein abundance of HNF4α-P1, HNF4α-P2 and TRIM24 in human liver samples. Statistical analysis as performed using the Kruskal-Wallis test followed by Dunn’s multiple-comparisons post hoc test with Benjamini-Hochberg correction for multiple testing. (D) PCA of HNF4α-P1, HNF4α-P2 and TRIM24 protein abundance. The biplot shows the distribution of samples accordng to experimental group and the relationships between the investigated proteins and the first two principal components. For both PCA biplots, ellipses illustrate the dispersion of each experimental group, and the percentage of variance explained by each principal component is indicated on the corresponding axis. Box plots show the median and interquartile range (IQR), with whiskers extending to the most extreme values within 1.5 x IQR. Significant pairwise comparisons are indicated by brackets: *P<0.05; **P<0.01.

At the transcript level, *TRIM24* expression was significantly lower in A group than in controls whereas the trend of *TRIM24* downregulation was not in B1 group even if liver fibrosis tissue is largely detected (Figure 4 - A) (Bou Saleh et al. 2021). In contrast, TGF-β1 was upregulated only in the B1 group. Actually, *HNF4α-P1* was the sole gene downregulated in both groups whilst *HNF4α-P2* transcript levels remained unchanged.

As shown on Figure 4 - B, samples grouped on the basis of the four genes expression by principal components analysis (PCA). However, A and B1 groups were not discriminated. But they both differed from control samples.

At the protein level, TRIM24 was decreased in both A and B1 groups (Figure 4 - C) whereas the other genes remained unchanged. Incidentally, the follow-up of the three genes was not insufficient to distinguish by principal component analysis the samples from A, B and control groups (Figure 4 - D).

### TRIM24 primarily susceptible to profiprogenic conditions exhibited a reverse behavior following transfection and revealed sensitivity to co-transfection with HNF4α in human IHH cells

Although the samples from control patients are free of cancer cells, their origin raises the question of a possible TRIM24 overexpression, given that liver tumors can affect adjacent health tissue. Besides, the significant down expression of TRIM24 in group A but not in group B1 suggested that fibrosis might not be the single factor involved in a reduced *TRIM24* RNA content. To decipher to which extent *TRIM24* expression can be changed, we investigated the response of TRIM24 to pro-inflammatory cytokines (TNF-α and IL-1β) or under TGF-β1-induced fibrogenic conditions in human IHH—HepG2 cells. Figure 5 - A indicated that *TRIM24* expression did not change after either treatment, whereas all the others genes (i.e. ALBUMIN, ONECUT1, HNF4α-P1 and -P2) showed response to TGF-β1 (Figure 5 - B). In addition, TNF-α and IL-1β influenced HNF4α-P1 and ONECUT1, respectively.

**Figure 5:**
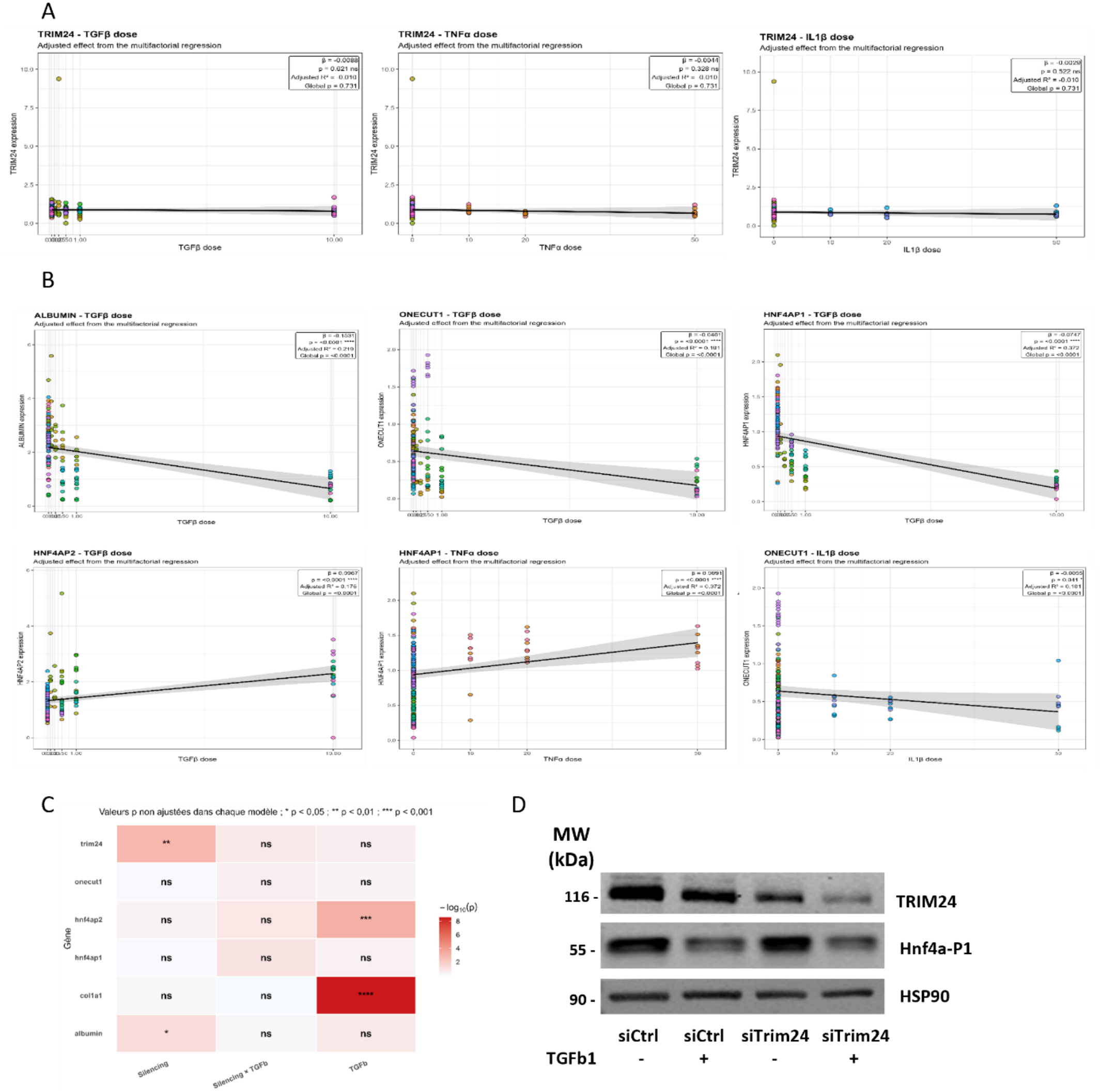
Modulation of gene expression in non-transfected and transfected IHH cells stimulated by pro-inflammatory and fibrogenic cytokines. (A, B) Relative mRNA expression of the indicated genes in non-transfected (NT) IHH cells exposed to the indicated concentrations of TGF-β1, TNF-α, and IL-1β. The effects of individual cytokines on gene expression were assessed using multiple linear regression, accounting for the concentrations of the other cytokines. Solid lines represent fitted regression models, with shaded areas indicated 95% confidence intervals. The regression coefficient (β), associated P value, adjusted coefficient of determination (R^2^), and overall model P value are indicated in each plot (C) Heatmap summarizing the effects of TRIM24 silencing, TGF-β1 treatment, and their interaction on the relative mRNA expression of the indicated genes in IHH cells transfected with control siRNA (siCtrl) or TRIM24-targeting siRNA (siTRIM24). Statistical analysis was performed using analysis of covariance (ANCOVA). The color scale represents -log_10_(P) values. (D) estern blots showing TRIM24 and HNF4α-P1 protein abundance in siCtrl- and siTRIM24-transfected IHH cells with or without TGF-β1 treatment HSP90 was used as a loading control ns, not significant; *p<0.05; **p<0.01; ***p<0.001; ****p<0.0001.

We then foresaw the possible effect of TRIM24 silencing onto the other genes. Cells were transfected with siTRIM24 or siCtrl and subsequently treated with TGF-β1 to assess the effects of TRIM24 depletion under fibrogenic conditions.

At the transcript level, the analysis of co-variance (ANCOVA) with TRIM24 silencing and TGF-β1 concentration as independent variables, demonstrated a significant reduction in *TRIM24* mRNA expression following siTRIM24 transfection, confirming the efficacy of the silencing approach at the RNA level. Apart from the hepatocyte-associated marker *ALB*, no other gene displayed altered expression levels in the siRNA cells (Figure 5C). when stimulated by 0.1 ng/mL TGF-β1, comparison of siTRIM24- and siCtrl-transfected cells revealed no significant differences in the expression of *COL1A1, HNF4α-P1, HNF4α-P2, ONECUT1,* or *ALB.* However, transfected cells, independently of siRNA, still exhibited a change in the expression of *COL1A1* and *HNF4α-P2* upon exposure to TGF-β1 (Figure 5 - C).

Change in protein translation of TRIM24 and HNF4α-P1 was then studied in conditions similar to the transcription analysis (Figure 5 - D). TRIM24 and HNF4α-P1 proteins did not significantly decrease in siTRIM24 compared with siCtrl-transfected IHH cells (p<0.072 and p<0.76, respectively). However, when siTRIM24 transfected cells were incubated with 0.1ng/ml TGF-β1, TRIM24 protein abundance was significantly reduced as compared with siCTRL-transfected IHH cells. In absence of transcription regulation, the reduced Trim24 protein evoked a degradation boost induced by the proapoptotic TGF-β1.

To further investigate TRIM24 regulation, IHH cells were transfected with expression plasmids encoding TRIM24, HNF4α-P1 or HNF4α-P2, either individually or in combination. Transcript expression was assessed in the presence and absence of TGF-β1. Plasmid-mediated overexpression of TRIM24, either alone or in combination with HNF4α-P1 or HNF4α-P2, was significant under both treatment conditions (Table 1). Similarly, significant overexpression of HNF4α-P1 and HNF4α-P2 was achieved when IHH cells were transfected with the corresponding plasmids, either alone or in combination with the TRIM24-encoding plasmid. ALB, ONECUT1 and COLA1 mRNA expression was not significantly affected by any of these transfections compared with empty vector-transfected cells (*Supplementary Fig. 2*). COL1A1 was however downregulated whatever the transfection was as compared with wild type IHH cells (*supplementary Fig 2A*)

**Table 1:** Effects of TRIM24 and HNF4α isoform overexpression on their respective mRNA expression levels in IHH cells in the presence or absence of TGF-β1. Relative mRNA abundance of TRIM24, HNF4α-P1 and HNF4α-P2 was assessed by qPCR in IHH cells transfected with the empty vector or expression plasmids encoding TRIM24, HNF4α-P1 or HNF4α-P2, either individually or in combination, in the absence or presence of TGF-β1 (10ng/mL). Data are presented as means ± SD. - * Versus empty vector in the absence of TGF-β1. - † Versus empty vector in the presence of TGF-β1. - ‡ Effect of TGF-β1 within the same transfection condition. - § TRIM24 + HNF4α-P1 versus TRIM24 in the absence of TGF-β1. - ‖ TRIM24 + HNF4α-P1 versus TRIM24 in the presence of TGF-β1. - ¶ TRIM24 + HNF4α-P2 versus TRIM24 in the presence of TGF-β1.

| **Transfection** | **TGF-β1 (ng/mL)** | ***TRIM24*** | ***HNF4A-P1*** | ***HNF4A-P2*** |
|---|---|---|---|---|
| Empty vector | 0 | 0.70 ± 0.12 | 1.13 ± 0.28 | 1.11 ± 0.27 |
|  | 10 | 0.66 ± 0.15 | 0.39 ± 0.16<sup>‡</sup> | 3.11 ± 0.74<sup>‡</sup> |
| TRIM24 | 0 | 15.44 ± 7.67<sup>*</sup> | 1.37 ± 0.31 | 0.93 ± 0.22 |
|  | 10 | 23.53 ± 6.70<sup>†‡</sup> | 0.43 ± 0.081<sup>‡</sup> | 3.08 ± 0.69<sup>‡</sup> |
| HNF4α-P1 | 0 | 0.71 ± 0.24 | 28.34 ± 14.05<sup>*</sup> | 0.91 ± 0.18 |
|  | 10 | 0.70 ± 0.26 | 34.37 ± 17.67<sup>†</sup> | 2.73 ± 0.84<sup>‡</sup> |
| HNF4α-P2 | 0 | 0.63 ± 0.10 | 1.23 ± 0.53 | 81.33 ± 22.20<sup>*</sup> |
|  | 10 | 0.78 ± 0.30 | 0.38 ± 0.19<sup>‡</sup> | 103.78 ± 57.12<sup>†</sup> |
| TRIM24 + HNF4α-P1 | 0 | 9.01 ± 2.68<sup>*§</sup> | 28.77 ± 8.87<sup>*</sup> | 0.91 ± 0.099 |
|  | 10 | 13.23 ± 3.41<sup>†‡¶</sup> | 29.54 ± 9.21<sup>†</sup> | 2.24 ± 0.76<sup>‡</sup> |
| TRIM24 + HNF4α-P2 | 0 | 12.11 ± 5.08<sup>*</sup> | 1.20 ± 0.31 | 113.21 ± 46.30<sup>*</sup> |
|  | 10 | 15.30 ± 6.44<sup>†¶</sup> | 0.34 ± 0.059<sup>‡</sup> | 142.49 ± 47.28<sup>†</sup> |

Incubation with TGF-β1 significantly increased TRIM24 mRNA expression in IHH cells transfected with the TRIM24-encoding plasmid alone or in combination with the HNF4α-P1-encoding plasmid, whereas no significant changes were observed under the other transfection conditions (Table 1). The unexpected increase of TRIM24 mRNA expression contrasted with the downregulation observed throughout the previous models.

Anyway, HNF4α-P1 and HNF4α-P2 remained responsive to TGF-β1 in cells transfected with the empty vector or the TRIM24-encoding plasmid alone, exhibiting the expected decreased and increased expression, respectively. Indeed, IHH cells transfected with the HNF4α-P2-encoding plasmid, either alone or in combination the TRIM24-encoding plasmid, still exhibited significant downregulation of HNF4α-P1 expression in response to TGF-β1, whereas no significant changes in HNF4α-P2 expression were detected. Conversely, in cells transfected with the HNF4α-P1-encoding plasmid, either alone or in combination with the TRIM24-encoding plasmid, TGF-β1 still significantly increased HNF4α-P2 expression but did not significantly affect HNF4α-P1 expression. Thus, overexpression of either HNF4α isoform was associated with a loss of detectable responsiveness of the corresponding transcript to TGF-β1.

Incubation with TGF-β1 still induced a significant increase in COL1A1 expression regardless of the transfection condition *(Supplementary Fig*. *S2A*). In contrast, although TGF-β1 significantly decreased ONECUT1 expression in non-transfected cells, this response remained significant only in cells transfected with the empty vector or co-transfected with TRIM24- and HNF4α-P2-encoding plasmid (*Supplementary Fig.S2B*). Remarkably, ALB mRNA abundance statistically decreased following TGF-β1 treatment exclusively in non-transfected IHH cells.

Interestingly, co-transfection with TRIM24- and HNF4α-P1-encoding plasmids resulted in a significant reduction in TRIM24 mRNA abundance compared with that observed following transfection with the TRIM24-encoding plasmid alone. The magnitude of this reduction as similar in untreated (41.6%, p= 0.0131) and TGF-β1-treated IHH cells (43.8%, p=0.00205). Co-transfection with the HNF4α-P2-encoding plasmid also reduced TRIM24 mRNA abundance, although this reduction reached statistical significance only in TGF-β1-treated cells (21.5%, p=0.6815, and 35.0%, p=0.0209, in untreated and TGF-β1-treated cells, respectively). Conversely, co-transfection with the TRIM24-encoding plasmid did not significantly affect the mRNA abundance of either overexpression HNF4α isoform, irrespective of TGF-β1 treatment.

To determine whether plasmid-mediated transcript overexpression translated into increased protein abundance, TRIM24, HNF4α-P1, and HNF4α-P2 protein levels were assessed following individual transfection and co-transfection, in the presence and absence of TGF-β.

Despite the significant increase in *TRIM24* mRNA expression, TRIM24 protein abundance was not significantly increased following transfection with the TRIM24 expression plasmid, either alone or in combination with the other expression plasmids (Figure 6 - A). No significant differences in TRIM24 proteins levels were detected among the transfection conditions, irrespective of TGF-β treatment. Although successful TRIM24 overexpression was confirmed at the transcript level, it could not be validated at the protein level under the experimental conditions tested.

**Figure 6:**
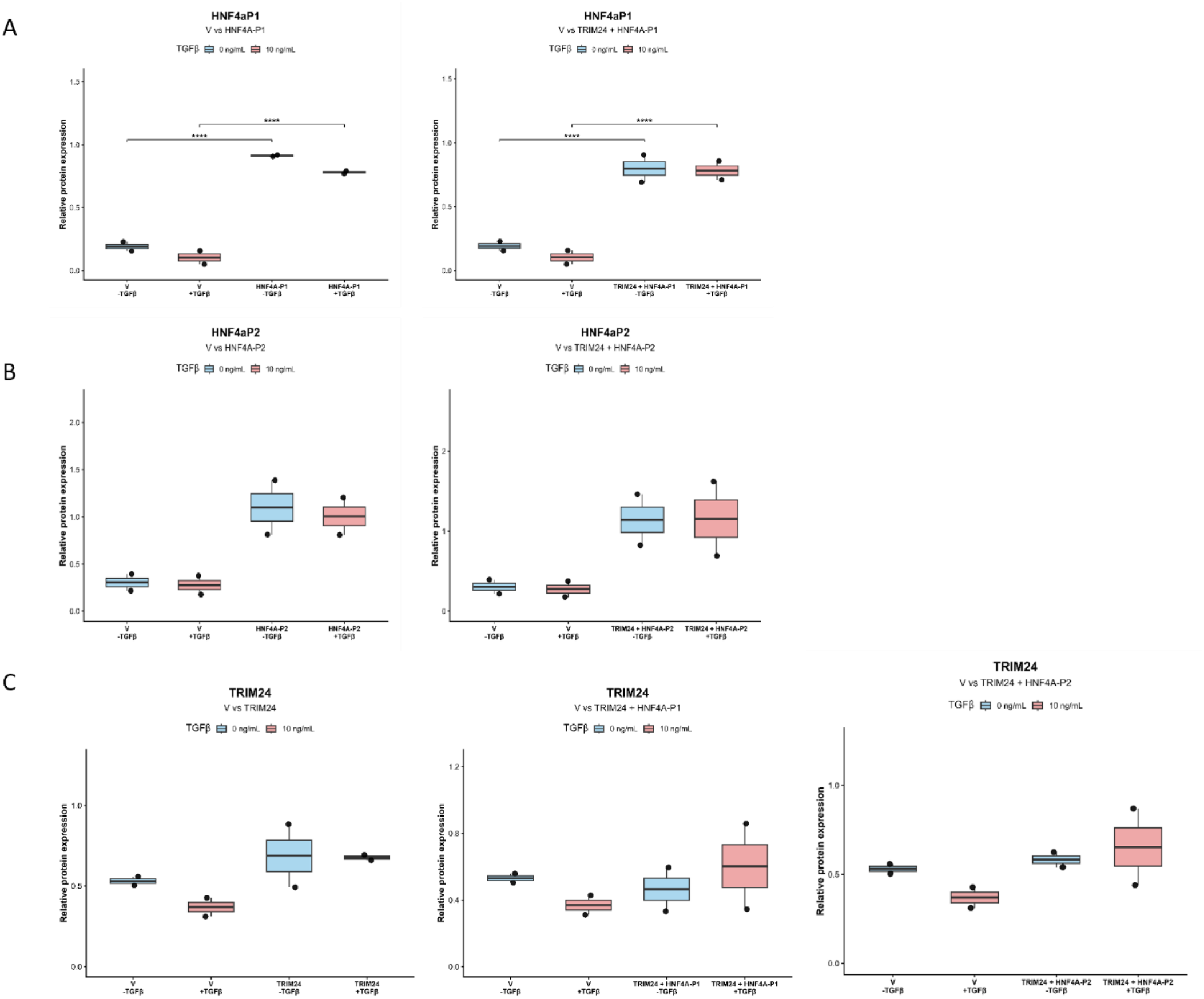
Effects of TRIM24, HNF4α-P1, and HNF4α-P2 overexpression on protein abundance in IHH cells. **(A)** Relative HNF4αP1 protein abundance following transfection with HNF4α-P1 alone or in combination with TRIM24. (B) Relative HNF4α-P2 protein abundance following transfection with HNF4α-P2 alone or in combination with TRIM24. (C) Relative TRIM24 protein abundance following transfection with TRIM24 alone or in combination with HNF4α-P1 or HNF4α-P2. Cells transfected with empty vectors (V) were used as controls. Protein abundance was assessed in the presence or absence of TGF-β1 (10 ng/mL). Statistical analysis was performed using two-way ANOVA, with transfection condition and TGF-β1 treatment as experimental factors, including their interaction, followed by Tukey’s multiple-comparisons post hoc test. Box plots show the median and interquartile range (IQR), with whiskers extending to the most extreme values within 1.5 x IQR. Significant pairwaise comparisons are indicated by brackets: ****p< 0.0001.

In contrast, HNF4α-P1 protein abundance was significantly increased following transfection with the HNF4α-P1 expression plasmid, both when introduced individually and when co-transfected with TRIM24 plasmid. This increase was observed in the presence and absence of TGF-β (Figure 6 - B). But, as for the absence of RNA changes following TGF-β treatment, there is no protein change induced by TGF-β in the IHH cells transfected with HNF4α-P1-encoding plasmid.

HNF4α-P2 protein abundance as well was not significantly increased relative to empty vector transfected cells following individual transfection with the HNF4α-P2 expression plasmid or co-transfection with trim24 expression plasmid, irrespective of TGF-β treatment (Figure 6 - C).

Together, these results demonstrate that plasmid-mediated overexpression was validated at both the transcript and protein levels for HNF4α-P1, whereas TRIM24 and HNF4α-P2 overexpression could not be confirmed at the protein level.

## Discussion

The present study aimed to investigate the regulation of TRIM24 during hepatic injury and fibrosis and to further characterize its relationships with transcription factors involved in the maintenance of hepatocyte identity. Although our initial observations suggested parallel alterations in TRIM24 and several hepatocyte-enriched transcription factors, particularly HNF4α-P1, comparison of different experimental models and manipulation of their expression revealed a more complex regulatory relationship. A major finding of this study is that reduced TRIM24 protein abundance is not restricted to fibrotic conditions and is not systematically associated with a concomitant reduction in its mRNA abundance. Furthermore, the reduction in TRIM24 protein abundance is not steadily accompanied by a decrease in HNF4α protein levels.

The reduction in hepatic TRIM24 protein abundance observed in the CCl_4_- and CDAA-induced fibrosis models is consistent with a potential involvement of TRIM24 in the response to chronic liver injury. Previous studies have demonstrated that constitutive or liver-specific deletion of *Trim24* in mice results in spontaneous hepatic steatosis, inflammation, injury and fibrosis, highlighting the contribution of TRIM24 to hepatic homeostasis (Jiang et al. 2015). However, our observations in the CCl_4_ model suggest that reduced TRIM24 abundance may not be specific to the fibrogenic process itself. Indeed, administration of the olive oil vehicle alone significantly decreased TRIM24 protein abundance although no fibrogenic tissue as detected (Bobowski-Gerard et al. 2022) , and no additional significant reduction was detected following CCl_4_ administration. A similar reduction was observed for HNF4α-P1 mRNA abundance in vehicle-treated animals. These findings indicate that the interpretation of changes observed in the CCl_4_ model requires consideration of the biological effects of the vehicle independently of those induced by the hepatotoxic agent.

Olive oil has previously been shown to modulate hepatic inflammatory and fibrogenic responses. In particular, its administration attenuated CCl_4_-induced liver injury and fibrosis in rodents, with associated changes in inflammatory mediators and hepatic stellate cell activation (Fang et al. 2008). Although differences in administration route, composition and exposure conditions prevent direct extrapolation of these findings to our experimental model, they demonstrate that olive oil cannot necessarily be considered a biologically inert vehicle. Whether the reduction in TRIM24 protein abundance observed in vehicle-treated animals results from inflammatory, metabolic or other adaptive responses remains to be determined. Nevertheless, the reduction observed in the CDAA model, independently of olive oil administration, suggests that distinct forms of hepatic injury or stimulation may converge on a comman alteration in TRIM24 protein abundance. Consequently, although TRIM24 deficiency may contribute to the development of liver fibrosis, as suggested by genetic models, the observed reduction in TRIM24 protein does not appear to constitute a fibrosis-specific response.

To investigate whether inflammatory or fibrogenic mediators could account for these alterations, we subsequently examined TRIM24 regulation in precious-cut liver slices (PCLS) and hepatocyte-derived cellular models. The spontaneous fibrogenic response occuring during PCLS culture was associated with alterations in the expression of transcriptional regulators involved in hepatocyte differentiation. However, because PCLS retain multiple hepatic cell populations and undergo tissue injury during preparation and culture, the observed changes may reflect the combined effects of hepatocellular damage, inflammatory responses and fibrogenic activation. The reduction in TRIM24 observed in this multicellular environment therefore cannot be attributed exclusively to its regulation within hepatocytes.

To reduce the possible effect of crosstalk with other cell types, investigation using hepatocyte-like cells were carried out. Exposure of Hepa1-6 cells to the profibrogenic TGF-β1 resulted in decreased *Trim24* mRNA abundance, whereas inflammatory stimulation did not consistently reproduce this response. Moreover, the effect of TGF-β1 on TRIM24 expression differed between Hepa1-6 cells and human immortalized hepatocytes (IHH), in which a comparable reduction was not systematically observed. Interstingly, the differential response of ONECUT1 between these cellular systems further suggests that differences in TGF-β responsiveness are not restricted to TRIM24. TGF-β signaling involves multiple SMAD-dependent ans SMAD-independent pathways, the relative contributions of which depend on cellular identity and the molecular environment (Derynck and Zhang 2003; Massagué 2012; Gaitantzi et al. 2018). Accordingly, differences in the differentiation status, transformation or immortalization of the two cellular models, as well as differences in their basal transcriptional networks, may influence their responses to TGF-β1. Although the possibility of species-dependent regulation cannot be excluded, the use of distinct cellular models prevents attribution of these differences exclusively to the host species.

To context-dependent nature of TGF-β-mediated transcriptional regulation has also been demonstrated for HNF4α. (Feng et al. 2024) reported that SMAD2/3-dependent recruitment of CBP/p300 to the *HNF4α promoter* contributes to the maintenance of its transcription in cooperation with C/EBPα, whereas prolonged TGF-β exposure can lead to C/EBPα depletion and subsequent loss of HNF4α expression. Furthermore, insulin signaling was shown to influence this regulatory process. These observations illustrate how the availability of transcription factors and corregulators, together with the activation of additional signaling pathways, may determine the direction and magnitude of the response to TGF-β. Similar context-dependent mechanisms could contribute to the differential regulation of TRIM24 observed in the present study. Overall, the inability of individual inflammatory or fibrogenic stimuli to consistently reproduce the reduction in TRIM24 protein abundance observed in liver tissues suggests that additional regulatory mechanisms or interactions between different hepatic cell populations may be involved.

The analysis of human liver samples further supported this interpretation. Despite differences in the transcriptional responses observed between the investigated pathological groups, reduced TRIM24 protein abundance emerged as a common feature. In particular, differences in *TGF-β1* mRNA abundance cannot be considered a direct measure of active TGF-β signaling, these findings might not reflect a systematic relationship between *TGF-β1* expression and TRIM24 protein abundance. Furthermore, unlike the parallel reduction of TRIM24 and HNF4α-P1 observed in some murine experimental conditions, reduced TRIM24 protein abundance in human liver samples was not systematically accompanied by a reduction in HNF4α-P1 or HNF4α-P2 protein abundance.

This latter observation is particularly relevant to the initial hypothesis that TRIM24 alterations during hepatic injury primarily reflect changes in hepatocyte identity. HNF4α occupies a central position within the transcriptional network controlling differentiated hepatocyte functions (Hayhurst et al., 2001). However, the absence of systematic concomitant changes in HNF4α and TRIM24 protein abundance suggests that their regulation may be partially independent. In addition, chronic liver injury is associated with substantial changes in the composition and functional states of hepatic cell populations, including macrophages, endothelial cells and mesenchymal cells (Watson et al. 2025; Ramachandran et al. 2019). Since the present analysis were performed on whole liver tissue, the reduction in TRIM24 abundance may reflect alterations occurring within hepatocytes, changes in non-parenchymal cells, modifications in the relative proportions of these populations, or a combination of these mechanisms. The involvement of non-parenchymal cells could therefore contribute to the differences observed between isolated hepatocyte-derived cells and multicellular liver models. These differences may also reflect cell type-dependent regulation of TRIM24 protein abundance. While hepatocytes may maintain a relatively stable pool of TRIM24 protein, other hepatic cell populations may exhibit different protein turnover dynamics and greater sensitivity to injury-associated stimuli, thereby contributing to the overall reduction in TRIM24 protein abundance observed in liver tissue. Rather than exclusively reflecting the status of the hepatocyte identity network, TRIM24 abundance may consequently integrate a broader range of cellular responses to hepatic injury. Cell-type-specific investigations will be required to establish the relative contribution of different hepatic populations to this alteration.

To further investigate the relationship between TRIM24 and hepatocyte identity-associated transcription factors, TRIM24 expression was manipulated in IHH cells. The parallel alterations observed in some experimental models initially suggested a functional relationship between TRIM24 and HNF4α-P1. However, neither silencing nor increasing TRIM24 mRNA abundance consistently altered the basal expression of HNF4α isoforms. It is therefore unlikely that TRIM24 directly regulates basal HNF4α expression. Nevertheless, modifications in the responses of the selected hepatocyte identity-associated transcription factors to TGF-β1 following TRIM24 silencing suggest that TRIM24 may contribute to the regulation of their responsiveness to extracellular stimuli. Such a context-dependent function would be consistent with the role of TRIM24 as a chromatin-associated transcriptional coregulator capable of integrating histone modifications and transcription factor-dependent regulatory signals (Isbel et al. 2023; Chaudhary et al. 2025).

An important finding arising from the manipulation of TRIM24 expression was the limited correspondence between changes in its mRNA and protein abundance. Despite effective reduction of TRIM24 mRNA following silencing, residual TRIM24 protein remained detectable, suggesting that protein turnover may contribute to its persistence following depletion of its transcripts. In this context, the effect of TGF-β1 should be considered not only in relation to its pro-fibrogenic activity but also to its potentiel pro-apoptotic effects in hepatocytes, involving reactive oxygen species, mitochondrial dysfunction and caspase activation (Black 2004). Interstingly, TRIM24 protein stability has been shown to be regulated in response to DNA damage through ATM-mediated phosphorylation at serine 768, promoting its autoubiquitination and subsequent proteasomal degradation (Jain et al. 2014). Thus, cellular stress associated with TGF-β1 stimulation may favor TRIM2 protein degradation, particularly when its replenishment is limited by the reduction in mRNA abundance following silencing. Such a mechanism could contribute to the differential regulation of TRIM24 mRNA and protein abundance observed under our experimental conditions. However, whether TGF-β1 directly or indirectly promotes TRIM24 protein degradation remains to be determined.

Conversely, the substantial increase in TRIM24 mRNA abundance following plasmid transfection as not accompanied by a detectable increase in TRIM24 protein abundance. These observations extend the apparent dissociation between transcript and protein levels identified in the murine and human liver samples. The relationship between mRNA and protein abundance is determined by multiple regulatory processes, including mRNA stability, translational efficiency and protein turnover (Buccitelli and Selbach 2020; Wu and Bazzini 2023; Samih et al. 2026). During dynamic cellular responses, differences in the kinetics of these processes may substantially attenuate or delay changes in protein abundance relative to changes in mRNA abundance. Beyond the mechanisms discussed above, the stability of TRIM24 may also depend on its association with other proteins. In this regard, TRIM24 has been shown to associate with other members of the transcriptional intermediary factor (TIF1) subfamily, forming distinct multiprotein complexes with TRIM33 (TIFγ), either alone or in association ith TRIM28 (TIFβ) (Herquel et al. 2011). Such protein-protein interactions may influence TRIM24 stability and its susceptibility to degradation. It is therefore conceivable that the incorporation of TRIM24 into multiprotein complexes contributes to the persistence of a relatively stable protein pool following silencing, whereas the availability of its interacting partners may influence the accumulation of newly synthesized TRIM24 following overexpression.

Whereas the absence of detectable protein accumulation following overexpression may involve limitations in translation, increased protein degradation or other factors affecting protein production and detection requires further investigation. Although the mechanisms responsible for these observations cannot be distinguished on the basis of the present data, they highlight the importance of investigating the regulation of TRIM24 beyond its transcript abundance. Furthermore, residual protein following silencing and the absence of confirmed protein overexpression should be considered when interpreting the functional consequences of these manipulations.

An unexpected observation arising from the overexpression experiments was the further increase in *TRIM24* mRNA abundance following TGF-β1 stimulation in IHH cells transfected with the TRIM24-encoding plasmid either alone or in combination with the HNF4α-P1-encoding plasmid. This response contrasts with the absence of significant modulation observed in non-transfected IHH cells. Given the magnitude of plasmid-mediated overexpression, the measured mRNA abundance is likely to predominantly reflect plasmid-derived transcripts. However, the respective contributions of endogenous and plasmid-derived transcripts to the TGF-β1-induced increase could not be determined. This observation highlights a limitation of the overexpression model when investigating the regulation of endogenous gene expression under pro-fibrogenic conditions.

Although the present results do not establish a systematic dependence of HNF4α expression on TRIM24, the co-transfection experiments raise the possibility of a regulatory relationship in the opposite direction. Indeed, the increase in *TRIM24* mRNA abundance following transfection was attenuated upon co-expression of HNF4α-P1 regardless of the profibrogenic conditions. Co-expression of HNF4α-P2 led to a similar TRIM24 decrease only following TGF-β treatment.

HNF4α isoforms generated from the P1 and P2 promoters differ in their N-terminal domains and exhibits distinct transcriptional regulatory properties (Herrera-Pulido et al. 2023). These differences may influence their interactions with transcriptional coregulators and their capacity to modulate gene expression. Interestingly, HNF4α-P1 overexpression was confirmed at the protein level, whereas equivalent confirmation was not obtained for HNF4α-P2. Therefore, the differential effects observed between the two co-transfection conditions cannot be attributed unequivocally to intrinsic functional differences between the isoforms but may instead reflect quantitative differences in their protein abundance. Furthermore, the absence of significant modulation of the corresponding HNF4α transcripts by TGF-β1 following overexpression may result from the substantial accumulation of plasmid-derived transcripts, potentially masking changes in endogenous gene expression. In the case of HNF4α-P1, the sustained increase in protein abundance in the presence and absence of TGF-β1 may account for the comparable attenuation of TRIM24 mRNA overexpression observed under both experimental conditions. These observations suggest that a sufficient level of HNF4α protein, as achieved upon HNF4α-P1 overexpression, may be required to counteract TRIM24 transcription.

The interpretation of the effect of HNF4α-P2 co-expression is, however, more complex. Since TGF-β1 promotes HNF4α-P2 expression in non-transfected IHH cells, it is conceivable that stimulation of endogenous HNF4α-P2 expression is maintained following plasmid transfection but remains undetectable due to the substantial abundance of plasmid-derived transcripts. Such a response could potentially contribute to the regulation of endogenous TRIM24 expression under pro-fibrogenic conditions. However, our experimental approach did not allow us to distinguish the relative contributions of endogenous and plasmid-derived transcripts for either HNF4α-P2 or TRIM24, precluding further conclusions regarding this potential regulatory mechanism. Moreover, in the absence of confirmed HNF4α-P2 protein overexpression, the attenuation of TRIM24 mRNA accumulation cannot be unequivocally attributed to increased HNFα-P2 protein abundance.

Interestingly, in IHH cells co-transfected with TRIM24- and HNF4α-P2-encoding plasmids, the absence of a significant TGF-β1-induced increase in TRIM24 mRNA abundance was accompanied by a significant decrease in endogenous HNF4α-P1 and ONECUT1 expression. These concomitant changes raise the possibility that additional components of the transcriptional network governing hepatocyte identity may contribute to the regulation of TRIM24 under pro-fibrogenic conditions. In particular, the potential relationship between ONECUT1 and TRIM24 warrants further investigation, although the presence observations do not establish a causal relationship between their respective changes in expression.

Furthermore, the attenuation of *TRIM24* mRNA overexpression in the presence of HNF4α-P1 does not necessarily imply direct repression of the endogenous *TRIM24* promoter. Since transcript abundance following transfection may include both endogenous and plasmid-derived mRNA, an effect on expression vector activity, transcript stability or other aspects of the transfection system cannot be excluded. This distinction is particularly important given that HNF4α-P1 overexpression alone did not produce a comparable reduction in endogenous *TRIM24* expression. Nevertheless, the co-transfection data suggest that HNF4α-P1 may influence TRIM24 regulation under particular molecular conditions and identify a potential regulatory relationship that warrants further investigation. The relative preservation of HNF4α abundance in human liver samples exhibiting reduced TRIM24 protein levels is compatible with partially independent regulation of the two proteins, although it does not establish a causal contribution of HNF4α-P1 to TRIM24 reduction.

Another noteworthy observation was that the significant downregulation of ALB expression induced by TGF-β1 in non-transfected IHH cells was no longer detected following transfection, including transfection with the empty vector. This observation suggests that the experimental context associated with transfection should be taken into consideration when interpreting the responsiveness of hepatocyte identity-associated genes to pro-fibrogenic stimulation. Nevertheless, the significant induction of COL1A1 expression across all experimental conditions indicates that transfected cells retained their responsiveness to TGF-β1, at least with respect to this fibrogenic marker.

Collectively, our findings indicate that reduced TRIM24 protein abundance represents a common response to several forms of hepatic injury or stimulation rather than a specific feature of liver fibrosis. Despite differences in transcript regulation between murine and human models, the alterations observed at the protein level suggest that mechanisms beyond transcriptional regulation contribute to the control of TRIM24 abundance. Furthermore, the absence of a systematic dependence of HNF4α expression on TRIM24, together with the potential contribution of non-parenchymal cells, questions the positioning of TRIM24 exclusively within the transcriptional network maintaining hepatocyte identity. HNF4α is a central regulator of hepatic transcriptional networks and contributes to the regulation of several transcription factors involved in the maintenance of hepatocyte identity (Eeckhoute et al. 2004; Parviz et al. 2003). In this context, the possible influence of HNF4α-P1 -and of HNF4α-P2 in profibrogenic conditions- on TRIM24 expression raises the possibility that TRIM24 may represent an additional target of HNF4α-mediated regulation. Further investigations aimed at identifying the cellular origin of TRIM24 alterations, determining the mechanisms governing its protein abundance and establishing whether HNF4α-P1 regulates TRIM24 expression through direct or indirect mechanisms will be necessary to clarify its role in hepatic homeostasis and chronic liver injury.

In conclusion, reduced hepatic TRIM24 protein abundance is not restricted to fibrotic conditions and occurs despite heterogeneous transcriptional responses in murine and human experimental models. The discrepancy between TRIM24 mRNA and protein abundance, further illustrated by silencing and overexpression experiments, suggests that the regulation of TRIM24 protein levels involves mechanisms beyond transcriptional control. Furthermore, the absence of systematic concomitant alterations in TRIM24 and HNF4α abundance questions the positioning of TRIM24 exclusively within the transcriptional network maintaining hepatocyte identity and raises the possibility of a broader regulatory role involving different hepatic cell populations. Manipulation of TRIM24 expression did not consistently affect HNF4α expression, whereas the co-transfection experiments suggest a potential influence of HNF4α-P1 or even of HNF4α-P2 on TRIM24 regulation. Further investigations are required to characterize this regulatory relationship and identify the cellular and molecular mechanisms underlying the reduction in TRIM24 protein abundance during hepatic injury.

### Author Contributions

R.Y contributed to data acquisition, analysis and interpretation, and drafted the manuscript. P. G. contributed to the critical revision of the manuscript for important intellectual content. M. R. provided scientific supervision, contributed substantially to data interpretation, the development of the scientific discussion and manuscript preparation and critical revision. All authors reviewed and approved the final version of the manuscript.

## Acknowledgments

The authors thank Inserm U1011 for providing specific research materials and biological samples, and the animal facility staff for animal care and technical assistance. The authors also thank Bobowski-Gerard Marie for her contribution to the establishment of the experimental mouse model.

## Data availability

The data supporting the finding of this study are available from the corresponding author upon reasonable request.

