## Supplementary figures for "Insights into TRIM24 regulation during hepatic fibrosis"

### Supplementary materials

**Figure S1 : Expression of Dio1 in murine liver tissue following induction of fibrosis by diet or carbon tetrachloride ($CCl4$) administration.** Relative Dio1 mRNA expression in liver samples from mice subjected to a control diet, sham treatment (olive oil injection), a choline-deficient amino acid-defined (CDAA) diet, or $CCl4$ administration. Statistical analysis was performed using one-way ANOVA followed by Tukey’s multiple-comparisons post hoc test. Box plots show the median and interquartile range (IQR), with whiskers extending to the most extreme values within 1.5xIQR.

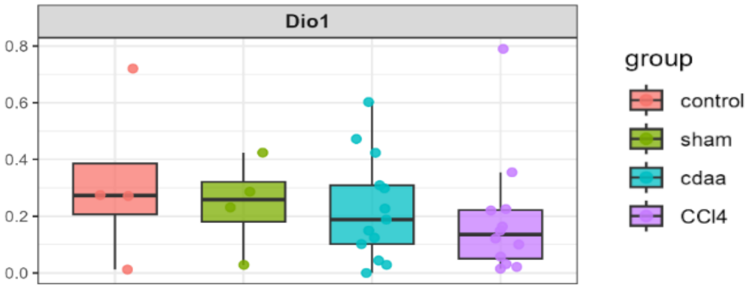

**Figure S2 : Effects of TRIM24 and HNF4α isoform overexpression on the expression of hepatocyte identity and fibrogenic markers in IHH cells in the presence or absence of TGF-β1.** Relative mRNA abundance of (A) COL1A1, (B) ONECUT1, and (C) ALB was assessed by qPCR in non-transfected (NT) IHH cells and in cells transfected with empty vector (Vector) or expression plasmids encoding TRIM24, HNF4α-P1 (P1), or HNF4α-P2 (P2), either individually or in combination, in the absence (blue) or presence (orange) of TGF-β1 (10ng/mL). Data are presented as boxploys showing the median and interquatrile range, with individual data points. Statistical differences were assessed using two-way ANOVA followed by Tukey’s multiple comparisons test. Brackets indicate significant differences between untreted abd TGF-β treated cells within each transfection condition.

**A**

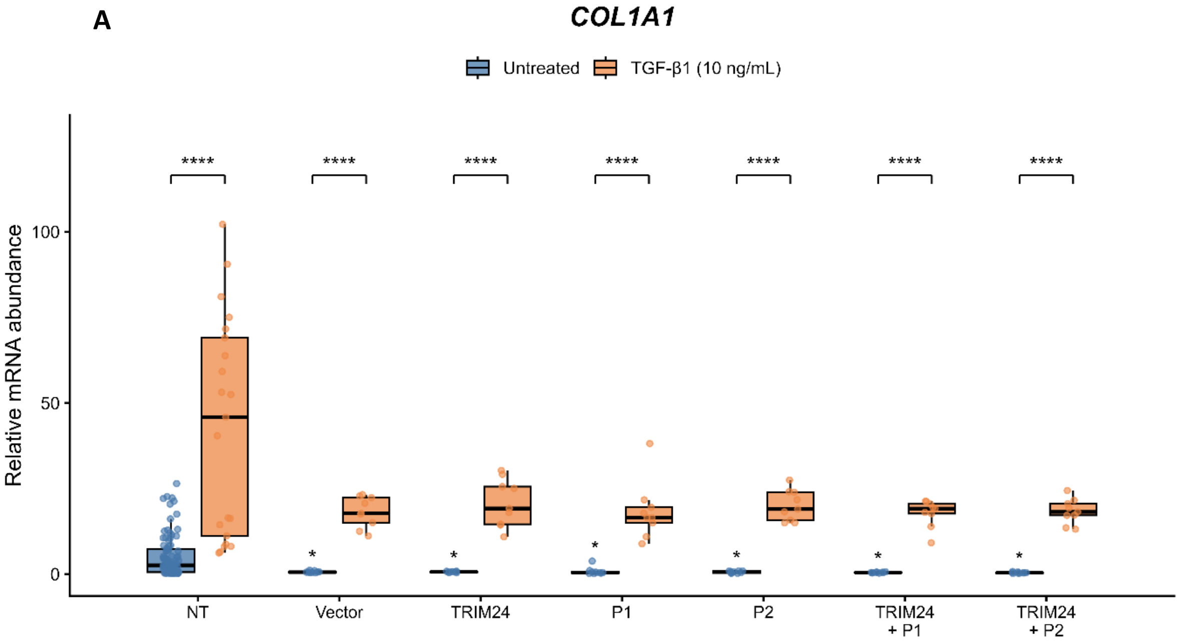

COL1A1
Untreated
TGF-β1 (10 ng/mL)
Relative mRNA abundance
100
50
0
****
****
****
****
****
****
****
*
*
*
*
*
*
NT
Vector
TRIM24
P1
P2
TRIM24 + P1
TRIM24 + P2


**B**

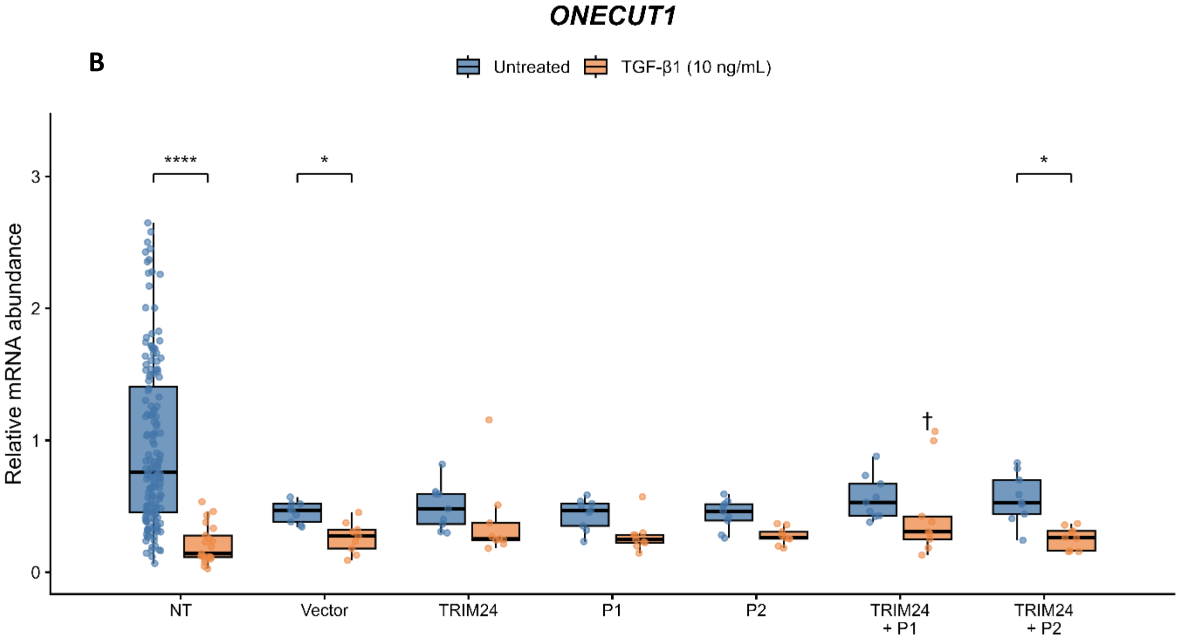

ONECUT1
Untreated
TGF-β1 (10 ng/mL)
Relative mRNA abundance
3
2
1
0
****
*
*
†
NT
Vector
TRIM24
P1
P2
TRIM24 + P1
TRIM24 + P2

**C**

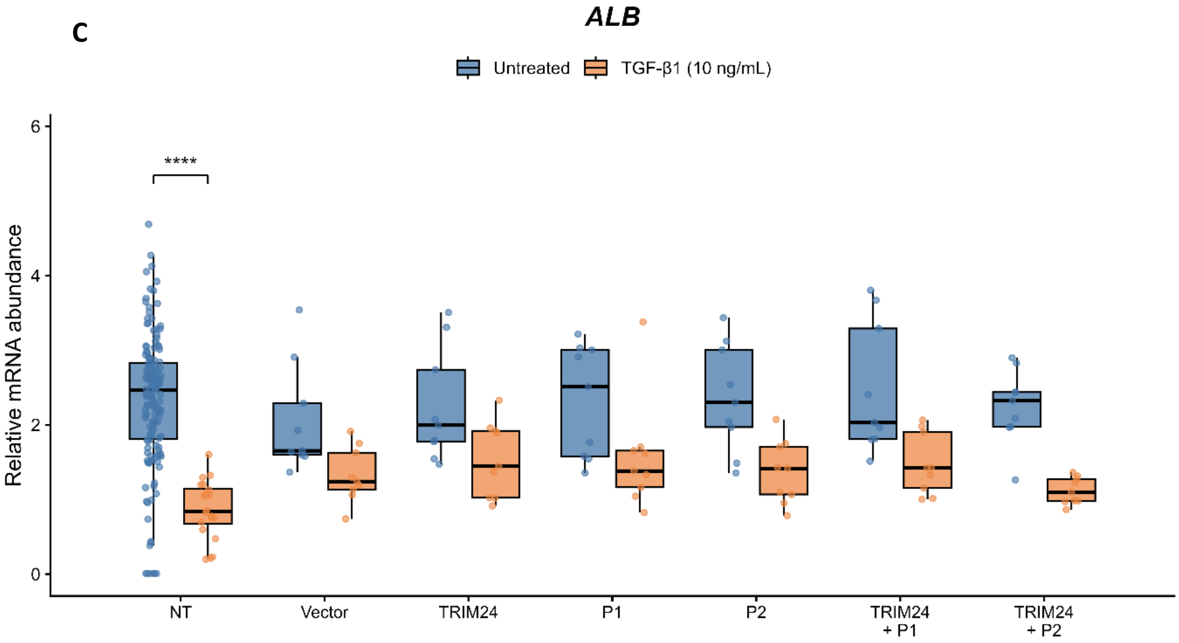

ALB
Untreated
TGF-β1 (10 ng/mL)
Relative mRNA abundance
6
4
2
0
****
NT
Vector
TRIM24
P1
P2
TRIM24 + P1
TRIM24 + P2
